# Triclabendazole targets albendazole-insensitive stem cells of the fox tapeworm *Echinococcus multilocularis*

**DOI:** 10.64898/2026.12.29.777384

**Authors:** Akito Koike, Monika Bergmann, Julia Loos, Philipp Zorn, Klaus Brehm

## Abstract

Chemotherapy of alveolar echinococcosis (AE), caused by the metacestode of the fox tapeworm *Echinococcus multilocularis*, relies on benzimidazoles, particularly albendazole (ABZ), which display predominantly parasitostatic rather than parasiticidal activity. We recently demonstrated that the somatic stem cells (germinative cells) of *E. multilocularis* retain their proliferative and regenerative capacity even after prolonged exposure to ABZ and preferentially express a potentially ABZ-resistant β-tubulin isotype (Tub-2) carrying a tyrosine residue at position 200. Interestingly, Y200-containing β-tubulin isotypes are also prominently expressed in the liver fluke *Fasciola hepatica*, against which the structurally distinct benzimidazole triclabendazole (TCBZ) displays pronounced activity. Here, using established in vitro cultivation systems for *E. multilocularis* metacestode vesicles and primary cells, we investigated the effects of TCBZ and its pharmacologically active sulfoxide metabolite (TCBZ-SX) on germinative cell function. In contrast to ABZ, both TCBZ and TCBZ-SX strongly impaired germinative cell proliferation under conditions in which the structural integrity of metacestode vesicles was largely maintained. Most importantly, parasite tissue exposed to either compound failed to regenerate metacestode vesicles even after prolonged cultivation in drug-free medium. The effects of TCBZ on germinative cells depended on both drug concentration and duration of exposure and were preceded by alterations in germinative cell morphology and mitotic activity. Furthermore, the pronounced inhibitory effect of TCBZ on germinative cell proliferation was maintained in the presence of ABZ. Importantly, the concentration of TCBZ-SX required to abolish parasite regeneration in vitro is within the range of peak plasma concentrations achievable in humans following administration of TCBZ at established therapeutic doses. Our findings demonstrate that the relative insensitivity of *E. multilocularis* stem cells to ABZ does not extend to all benzimidazoles and provide a rationale for the development of parasiticidal treatment regimens for AE based on the complementary activities of ABZ and TCBZ.

## Introduction

The metacestode larval stage of the fox tapeworm *Echinococcus multilocularis* causes alveolar echinococcosis (AE), a severe zoonotic disease characterized by infiltrative, tumor-like growth of the parasite tissue, primarily in the liver of the intermediate host (Brunetti et al., 2010; Wen et al., 2019). Although radical surgical resection of the parasite lesion can be curative, a considerable proportion of patients with AE depend on long-term chemotherapy with benzimidazoles, particularly albendazole (ABZ). Despite the considerable improvement in the prognosis of patients with AE following the introduction of benzimidazole chemotherapy, the effects of ABZ on the parasite are generally considered parasitostatic rather than parasiticidal (Brunetti et al., 2010; Wen et al., 2019; Autier et al., 2024). Consequently, treatment often must be continued throughout the patient’s lifetime, and the development of compounds with parasiticidal activity remains a major objective in AE research (Hemphill et al., 2014).

The proliferative and regenerative capacity of the *E. multilocularis* metacestode depends on a population of somatic stem cells (germinative cells; GC) which constitute the only proliferating cell population of the metacestode and give rise to its differentiated cell types (Koziol et al., 2014; Brehm and Koziol, 2017). Hence, elimination or irreversible inactivation of GC is considered a prerequisite for parasiticidal chemotherapy of AE (Brehm and Koziol, 2014; Lundström-Stadelmann et al., 2019). In a recent study, we demonstrated that GC retain their proliferative and developmental capacity even after prolonged exposure to ABZ and that primary cells derived from ABZ-treated parasite tissue can regenerate metacestode vesicles upon drug withdrawal (Bergmann et al., 2026). Furthermore, we demonstrated that GC preferentially express the β-tubulin isotype Tub-2, which carries a tyrosine residue at amino acid position 200 (Y200), whereas the other two β-tubulin isotypes expressed in the metacestode carry a phenylalanine residue at this position (F200). Since the F200Y substitution has repeatedly been associated with benzimidazole resistance in parasitic nematodes (Kwa et al., 1994; Dilks et al., 2020), we proposed that the preferential expression of Tub-2 in GC accounts, at least in part, for their reduced susceptibility to ABZ and, consequently, for the predominantly parasitostatic activity of this compound against *E. multilocularis* (Bergmann et al., 2026).

Interestingly, β-tubulin isotypes carrying Y200 are also prominently expressed in the liver fluke *Fasciola hepatica*. Of the six β-tubulin isotypes identified in this parasite, three carry tyrosine at position 200, two phenylalanine, and one leucine (Ryan et al., 2008). Subsequent investigations revealed considerable differences in the expression of individual β-tubulin isotypes between developmental stages and tissues, with a Y200-containing isotype representing the predominant β-tubulin transcript in adult flukes (Fuchs et al., 2013). Whereas ABZ displays limited activity against immature stages of *F. hepatica* and is not recommended for the treatment of human fascioliasis, the structurally distinct benzimidazole derivative triclabendazole (TCBZ) is highly effective against both immature and adult liver flukes (Boray et al., 1983; Fairweather and Boray, 1999; Fairweather et al., 2020). TCBZ is metabolized to its sulfoxide and sulfone derivatives, and considerable activity against *F. hepatica* has been demonstrated for both the parent compound and its metabolites (Stitt and Fairweather, 1993; Halferty et al., 2009).

Although the precise molecular mode of action of TCBZ remains incompletely understood, numerous investigations on *F. hepatica* have documented profound effects of TCBZ and its metabolites on microtubule-dependent cellular processes, including tegumental organization, intracellular transport, and reproductive processes (Stitt and Fairweather, 1993; Robinson et al., 2002; Halferty et al., 2009). Molecular modelling and docking studies have suggested that TCBZ and ABZ differ in the way they interact with β-tubulin (Robinson et al., 2004; Ranjan et al., 2017; Fairweather et al., 2020). Furthermore, investigations using yeast strains expressing different human β-tubulin isotypes demonstrated that a β-tubulin isotype associated with reduced susceptibility to ABZ does not necessarily confer reduced susceptibility to TCBZ (Garge et al., 2021). However, in contrast to the situation described for several benzimidazoles in parasitic nematodes, resistance to TCBZ in *F. hepatica* has not been consistently associated with alterations in β-tubulin sequences or in the expression of individual β-tubulin isotypes (Robinson et al., 2002; Ryan et al., 2008; Fuchs et al., 2013). Moreover, recent investigations demonstrated that TCBZ and its metabolites, unlike a range of other benzimidazoles including ABZ, interfere with mitochondrial succinate dehydrogenase activity in *E. multilocularis* and other helminths (Kämpfer et al., 2026). Thus, despite their classification as benzimidazoles, ABZ and TCBZ differ in their effects on cellular processes and might also differ considerably in their activity against individual parasite cell populations.

TCBZ has previously been investigated as a potential alternative to ABZ for the treatment of AE, and activity against *E. multilocularis* metacestode vesicles has been demonstrated in vitro (Richter et al., 2013; Hemphill et al., 2014). These investigations, however, relied on parameters reflecting the structural integrity or overall viability of parasite tissue. As demonstrated in our previous study on ABZ, even extensive structural damage to metacestode vesicles does not necessarily result in a loss of the regenerative capacity of the parasite and may therefore be of limited predictive value with respect to the parasiticidal activity of a compound (Bergmann et al., 2026). Whether TCBZ affects the proliferative and regenerative capacity of *E. multilocularis* GC has not yet been specifically addressed.

Given the pronounced activity of TCBZ against *F. hepatica*, the prominent expression of Y200-containing β-tubulin isotypes in this parasite, and the indications of differences in the molecular modes of action of ABZ and TCBZ, we investigated whether TCBZ and its pharmacologically active sulfoxide metabolite (TCBZ-SX) display activity against the GC of *E. multilocularis*, which are largely insensitive to ABZ. Using established in vitro cultivation systems for metacestode vesicles and primary cells (Spiliotis et al., 2004; Spiliotis et al., 2008; Spiliotis et al., 2010), we assessed the effects of these compounds on metacestode integrity, GC proliferation, and the capacity of parasite tissue to regenerate metacestode vesicles following drug withdrawal. Furthermore, we investigated the effects of combined treatment with ABZ and TCBZ, as well as the short-term effects of TCBZ on mitotic activity and GC morphology. Our results demonstrate that the relative insensitivity of GC to ABZ does not extend to TCBZ and suggest that the complementary activities of these two benzimidazoles could be exploited for the development of parasiticidal treatment regimens for AE.

## Materials and Methods

### Parasite material and in vitro cultivation

All experiments were performed using the *E. multilocularis* isolates H95 (Jura et al., 1996; Herz et al., 2024) and GH09 (Tappe et al., 2007). In vitro cultivation of metacestode vesicles, isolation of primary cells from metacestode tissue, and cultivation of primary cells under axenic conditions were performed as previously described (Spiliotis and Brehm, 2009; Bergmann et al., 2026).

### Compounds

ABZ was purchased from Sigma-Aldrich. Albendazole sulfoxide (ABZ-SX) and triclabendazole (TCBZ) were obtained from Biomol, and triclabendazole sulfoxide (TCBZ-SX) was obtained from Vetranal. Compounds were dissolved in dimethyl sulfoxide (DMSO) and added to the cultures at the concentrations indicated in the respective figure legends. Cultures containing the corresponding concentrations of DMSO served as controls.

### Drug treatment of metacestode vesicles

To assess the effects of benzimidazoles on metacestode integrity, vesicles were continuously incubated in the presence of the respective compounds for 14 or 28 days, and the number of morphologically intact vesicles was determined microscopically. For analysis of proliferative activity following prolonged drug exposure, metacestode vesicles were treated with the respective compounds for 10 or 14 days. Following removal of the compounds, vesicles were maintained in drug-free medium for 24 h and subsequently subjected to a 5-h EdU pulse (Koziol et al., 2014; Herz et al., 2024). For morphological analyses, vesicles were examined directly after 10 days of drug treatment. To investigate the effects of short-term drug exposure on mitotic activity and Tub-2 distribution, metacestode vesicles were incubated for 24 h with colchicine (Biomol; 100 µM), ABZ (10 µM), TCBZ (30 µM), or a combination of ABZ (10 µM) and TCBZ (30 µM). Vesicles were fixed immediately after treatment and processed for immunofluorescence staining. Due to differences in the final DMSO concentrations, separate solvent controls were used for treatment with ABZ alone (DMSO 1) and for treatment with TCBZ alone or in combination with ABZ (DMSO 2).

### Drug treatment of primary cell cultures

Primary cells (Spiliotis et al., 2008; Spiliotis and Brehm, 2009) isolated from untreated metacestode vesicles were incubated in the presence of the respective compounds for 3, 7, or 10 days. Following removal of the compounds, cultures were maintained in drug-free medium for either 24 h or 14 days to assess short-term and long-term recovery of proliferative activity, respectively. At the end of the respective recovery periods, cultures were subjected to a 5-h EdU pulse and subsequently fixed as previously described (Koziol et al., 2014; Herz et al., 2024; Bergmann et al., 2026).

### Regeneration assays

To assess the effects of TCBZ and TCBZ-SX on the capacity of primary cells to generate metacestode vesicles, two complementary experimental approaches were employed. First, intact metacestode vesicles were treated for 10 days with 30 µM TCBZ, 30 µM TCBZ-SX, or DMSO. Primary cells were subsequently isolated from the treated vesicles and cultivated in drug-free medium for 28 days. Cell aggregation was assessed after 4 days, and the formation of new metacestode vesicles was assessed after 28 days. Second, primary cells isolated from untreated metacestode vesicles were cultivated for 21 days in the continuous presence of TCBZ or TCBZ-SX at concentrations of 3, 10, or 30 µM, or in the presence of DMSO. The number of newly formed metacestode vesicles was determined at the end of the cultivation period. For both experimental approaches, approximately 1.5 × 10⁴ primary cells per well were seeded into 96-well plates in 200 µL of conditioned medium consisting of equal volumes of A6 and B4 medium (Spiliotis et al., 2010; Koike et al., 2022). Cultures were maintained under axenic conditions in a nitrogen atmosphere (Spiliotis et al., 2004; Spiliotis and Brehm, 2009), and half of the culture medium was replaced every 3–4 days. Newly formed metacestode vesicles were counted by light microscopy.

### EdU incorporation and quantification of proliferating cells

EdU incorporation and detection were performed as previously described (Koziol et al., 2014; Bergmann et al., 2026). Briefly, metacestode vesicles and primary cell cultures were incubated with 50 µM 5-ethynyl-2′-deoxyuridine (EdU) for 5 h, followed by fixation and detection of incorporated EdU. Nuclei were counterstained with DAPI. Depending on the experimental setup, the percentage of EdU-positive cells relative to the total number of DAPI-positive nuclei and/or the densities of EdU-positive cells and total nuclei per 10,000 µm² were determined. Where several microscopic fields and technical replicates were analyzed per biological replicate, the corresponding values were averaged prior to statistical analysis.

### Immunofluorescence staining

Immunofluorescence staining using the monoclonal antibody Tub 2.1 directed against *E. multilocularis* β-tubulin Tub-2 and the antibody recognizing histone H3 phosphorylated at serine 10 (pH3S10) was performed as previously described (Bergmann et al., 2026). Nuclei were counterstained with DAPI. For quantification of mitotic activity following 24 h of drug exposure, ten metacestode vesicles per treatment condition were analyzed in a single experiment. Mean values and standard deviations were calculated from these ten technical replicates.

### ATP-based cell viability assay

The effects of ABZ, TCBZ, and their respective sulfoxide metabolites on cellular ATP levels in primary cell cultures were assessed using the CellTiter-Glo® luminescent cell viability assay (Promega). Approximately 2.25 × 10³ primary cells per well were seeded into 384-well plates in 100 µL of conditioned medium (50% A6 and 50% B4 medium) containing the respective compounds at the indicated concentrations. Cultures were incubated at 37°C under axenic conditions for 3 days. The CellTiter-Glo assay was performed according to the manufacturer’s instructions, with the modification that Triton X-100 was included at a final concentration of 1%. Luminescence was measured using a SpectraMax iD3 multimode microplate reader (Molecular Devices) and normalized to the corresponding DMSO-treated controls. Three independent biological experiments, each comprising three technical replicates per treatment condition, were performed. Mean values of the technical replicates were used for statistical analysis (Koike et al., 2022; Koike et al., 2026).

### Statistical analysis

Statistical analyses were performed using GraphPad Prism (version 9.5.1). Data are presented as means ± standard deviations unless otherwise indicated. For experiments comprising multiple technical replicates per biological replicate, the values obtained from technical replicates were averaged, and the resulting biological replicate means were used for statistical analysis. Data on proliferative activity in metacestode vesicles were analyzed using one-way analysis of variance (ANOVA) followed by Dunnett’s multiple comparisons test against the respective DMSO controls. For the short-term drug exposure experiment, mitotic activity was analyzed using one-way ANOVA followed by Dunnett’s multiple comparisons test, based on ten individual vesicles per treatment condition obtained from a single biological experiment. The statistical comparisons in this experiment thus reflect variation among vesicles within a single experiment. The half-maximal inhibitory concentration (IC₅₀) for inhibition of EdU incorporation by TCBZ was determined by nonlinear regression using a sigmoidal concentration-response model with the upper and lower plateaus constrained to 100% and 0%, respectively, and the Hill slope fixed at −1. Data obtained with the ATP-based assay were analyzed using repeated measures one-way ANOVA with Geisser–Greenhouse correction followed by Dunnett’s multiple comparisons test against the respective DMSO controls. The statistical tests employed for the remaining experiments and the numbers of biological and technical replicates are specified in the respective figure legends.

### Ethics statement

Animal maintenance and all procedures involving experimental animals were performed in strict accordance with German (Deutsches Tierschutzgesetz, TierSchG) and European (Directive 2010/63/EU) regulations on the protection of animals. The protocol was approved by the Ethics Committee of the Government of Lower Franconia under permit number 55.2.2-2532-2-1824-10.

## Results

### Differential effects of benzimidazoles on metacestode vesicle integrity

We first investigated the effects of TCBZ on the structural integrity of *E. multilocularis* metacestode vesicles in comparison with those of ABZ. Representative images of metacestode vesicles after 14 days of exposure to the respective compounds are shown in Fig. 1A. In accordance with our previous observations (Bergmann et al., 2026), exposure to 10 µM ABZ resulted in pronounced morphological alterations, characterized by the collapse of metacestode vesicles and the loss of their typical vesicular appearance. In contrast, metacestode vesicles exposed to TCBZ largely retained their characteristic morphology even at concentrations considerably higher than those at which ABZ induced extensive structural damage. Most notably, even after 14 days of exposure to 30 µM TCBZ, most metacestode vesicles remained structurally intact.

**Figure 1.**
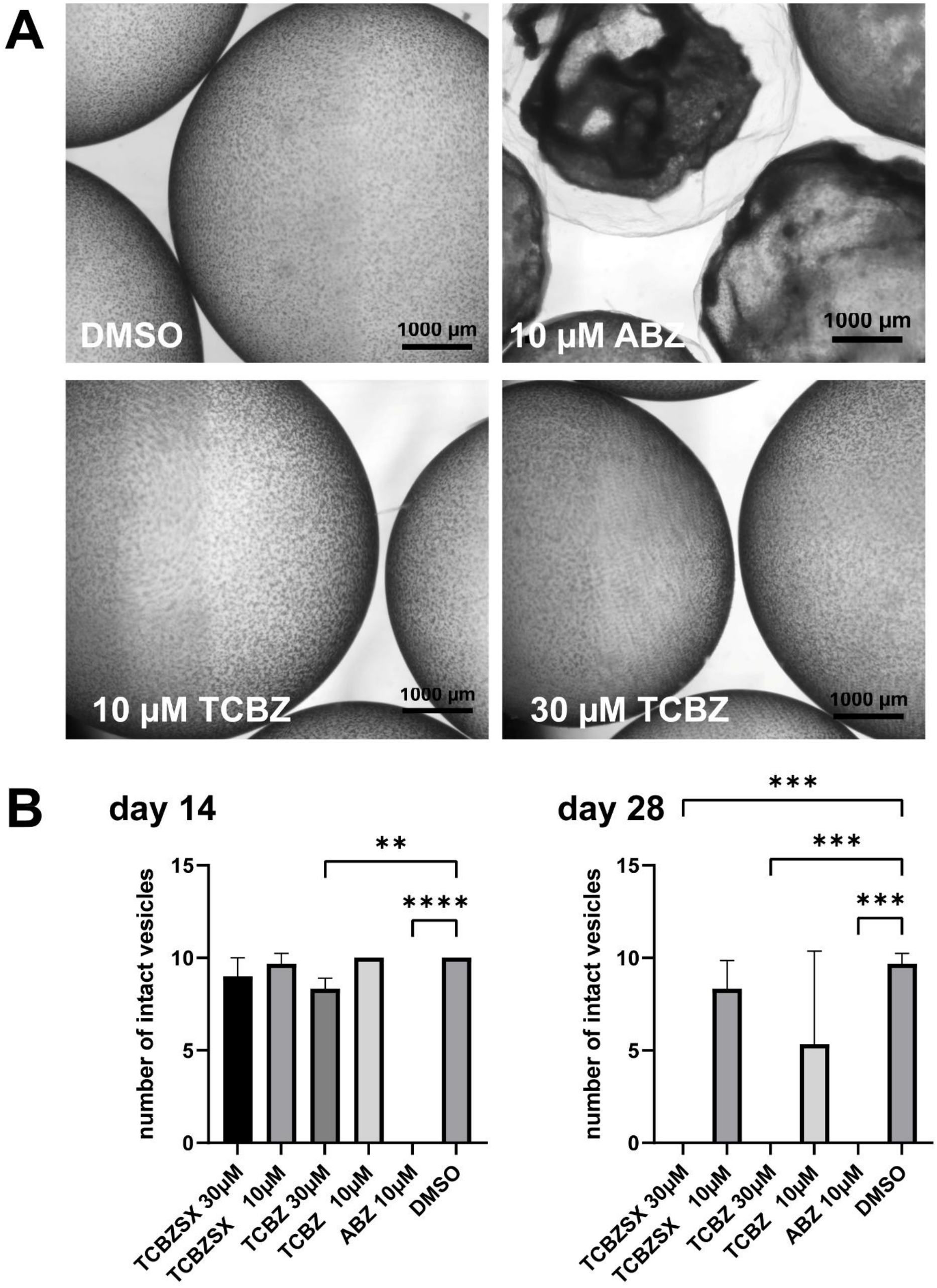
Differential effects of ABZ and TCBZ on the structural integrity of *E. multilocularis* metacestode vesicles. (A) Representative light microscopic images of metacestode vesicles after 14 days of treatment with DMSO (solvent control), albendazole (ABZ), or triclabendazole (TCBZ) at the indicated concentrations. Note the collapse of ABZ-treated vesicles, whereas TCBZ-treated vesicles largely retain their structural integrity. Scale bars, 1 mm. (B) Quantification of structurally intact metacestode vesicles after 14 and 28 days of treatment with ABZ, TCBZ, or triclabendazole sulfoxide (TCBZ-SX) at the indicated concentrations. Three independent biological replicates were performed, each comprising three technical replicates with ten vesicles per technical replicate. The mean of the three technical replicates within each biological replicate was used as a single value for statistical analysis. Bars represent means ± SD (n = 3 biological replicates). Statistical significance relative to the DMSO control was assessed separately for each time point using one-way ANOVA followed by Dunnett’s multiple comparisons test. ns, not significant; *P* < 0.05 (*), P < 0.01 (**), P < 0.001 (***), *P* < 0.0001 (****).

To investigate whether these differences persisted upon prolonged drug exposure, we quantified the proportion of structurally intact metacestode vesicles after 14 and 28 days of treatment (Fig. 1B). In addition to TCBZ, we included its pharmacologically active sulfoxide metabolite, TCBZ-SX, in these analyses (Stitt and Fairweather, 1993; Halferty et al., 2009). After 14 days of treatment with 10 µM ABZ, no structurally intact metacestode vesicles remained. At the same concentration of TCBZ or TCBZ-SX, however, vesicle integrity was largely preserved, and even at 30 µM of either compound, most vesicles remained intact. Prolongation of the treatment period to 28 days revealed that both TCBZ and TCBZ-SX were also capable of inducing extensive structural damage to metacestode vesicles. At 30 µM, no structurally intact vesicles remained after 28 days of exposure to either compound, whereas at 10 µM, a substantial proportion of metacestode vesicles retained their structural integrity even after this prolonged treatment period. Overall, TCBZ and TCBZ-SX displayed very similar concentration- and time-dependent effects on metacestode vesicle integrity.

Taken together, these experiments revealed marked differences between ABZ and TCBZ in their effects on the structural integrity of *E. multilocularis* metacestode vesicles. Whereas ABZ induced vesicle collapse within 14 days, considerably higher concentrations and longer exposure periods were required to obtain comparable effects with TCBZ or its sulfoxide metabolite. Interestingly, the delayed loss of vesicle integrity upon TCBZ and TCBZ-SX treatment was reminiscent of our previous observations on metacestode vesicles experimentally depleted of GC, which initially retained their structural integrity but eventually collapsed after several weeks, presumably due to the lack of continuous replacement of differentiated cells (Schubert et al., 2014; Koziol et al., 2014). Furthermore, we have recently demonstrated that even extensive structural damage to metacestode vesicles upon ABZ treatment is not necessarily accompanied by the elimination of GC (Bergmann et al., 2026). We therefore next investigated whether TCBZ and TCBZ-SX, despite their comparatively limited effects on metacestode vesicle integrity during the first 14 days of treatment, interfere with the proliferative activity of GC.

### TCBZ strongly impairs GC proliferation in metacestode vesicles

Given our previous observation that a substantial proportion of GC retain their proliferative capacity even after prolonged exposure to ABZ (Bergmann et al., 2026), we next investigated the effects of TCBZ on GC proliferation in metacestode vesicles. To this end, two independent series of experiments, each comprising three biological replicates, were performed. In the first series, metacestode vesicles were exposed to TCBZ for 10 days to assess its effects on GC proliferation and the overall cell density of the germinal layer (Fig. 2). In the second series, the treatment period was extended to 14 days, and a broader range of TCBZ concentrations was employed to further characterize the concentration dependence of its effects on GC proliferation and to determine the IC₅₀ (Fig. 3). In both experimental series, metacestode vesicles were transferred to drug-free medium for 24 h prior to a 5-h EdU pulse.

**Figure 2.**
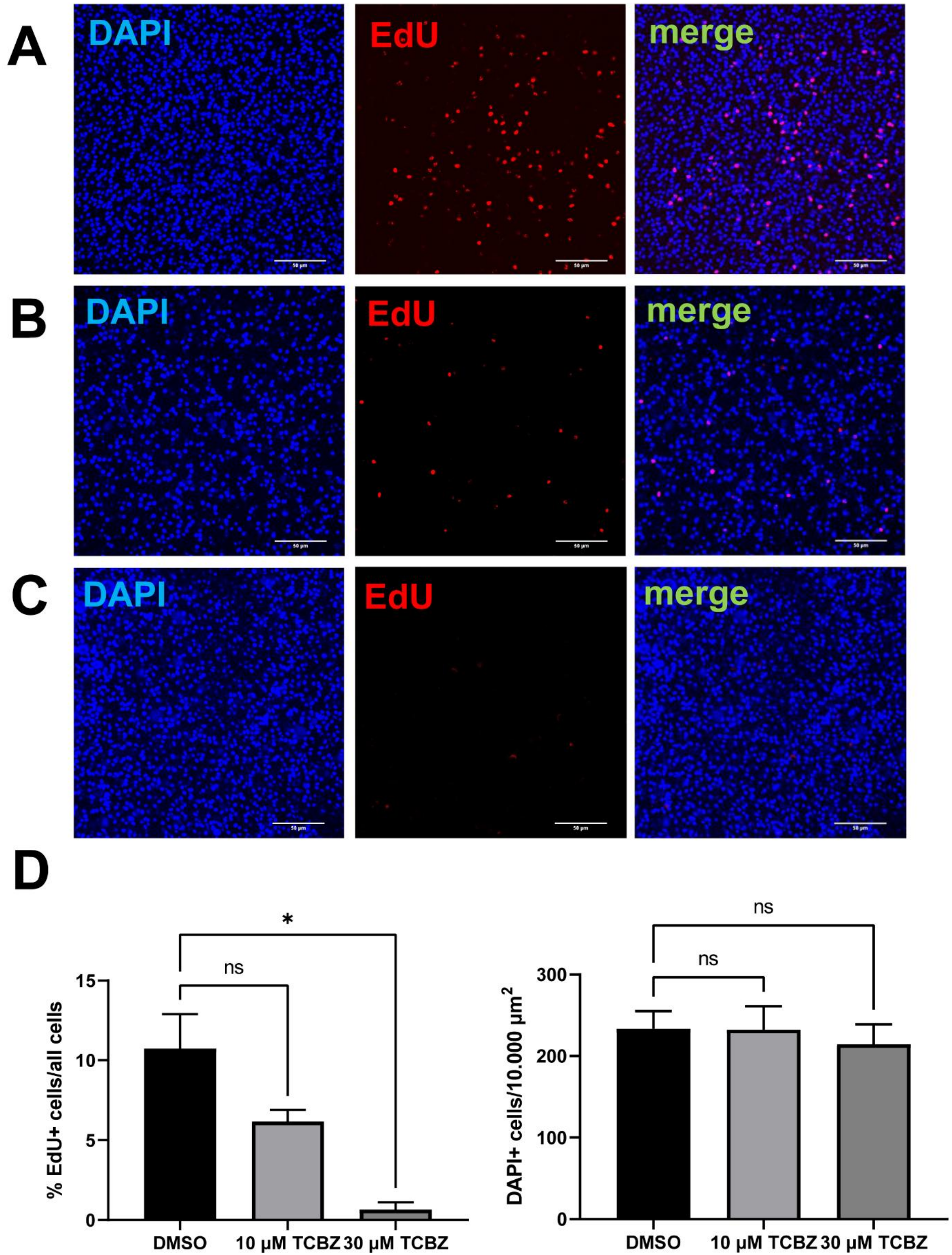
Effects of TCBZ on proliferating germinative cells of *E. multilocularis* metacestode vesicles. (A–C) Representative fluorescence microscopic images of the germinal layer of metacestode vesicles after 10 days of treatment with DMSO (A), 10 µM TCBZ (B), or 30 µM TCBZ (C). Following drug exposure, metacestode vesicles were cultivated in drug-free medium for 24 h prior to a 5-h EdU pulse. Cells in S phase were visualized by EdU incorporation (red), and nuclei were counterstained with DAPI (blue). Individual fluorescence channels and merged images are shown as indicated. Scale bars, 50 µm. (D) Percentage of EdU+ cells relative to the total number of cells (DAPI+ nuclei; left) and total cell density (DAPI+ nuclei per 10,000 µm² of germinal layer; right). Three independent biological replicates were performed, each comprising three technical replicates. Three microscopic fields were analyzed per technical replicate. The mean of the three technical replicates within each biological replicate was used as a single value for statistical analysis. Bars represent means ± SD (n = 3 biological replicates). Statistical significance relative to the DMSO control was assessed using one-way ANOVA followed by Dunnett’s multiple comparisons test. ns, not significant; *P* < 0.05 (*).

**Figure 3.**
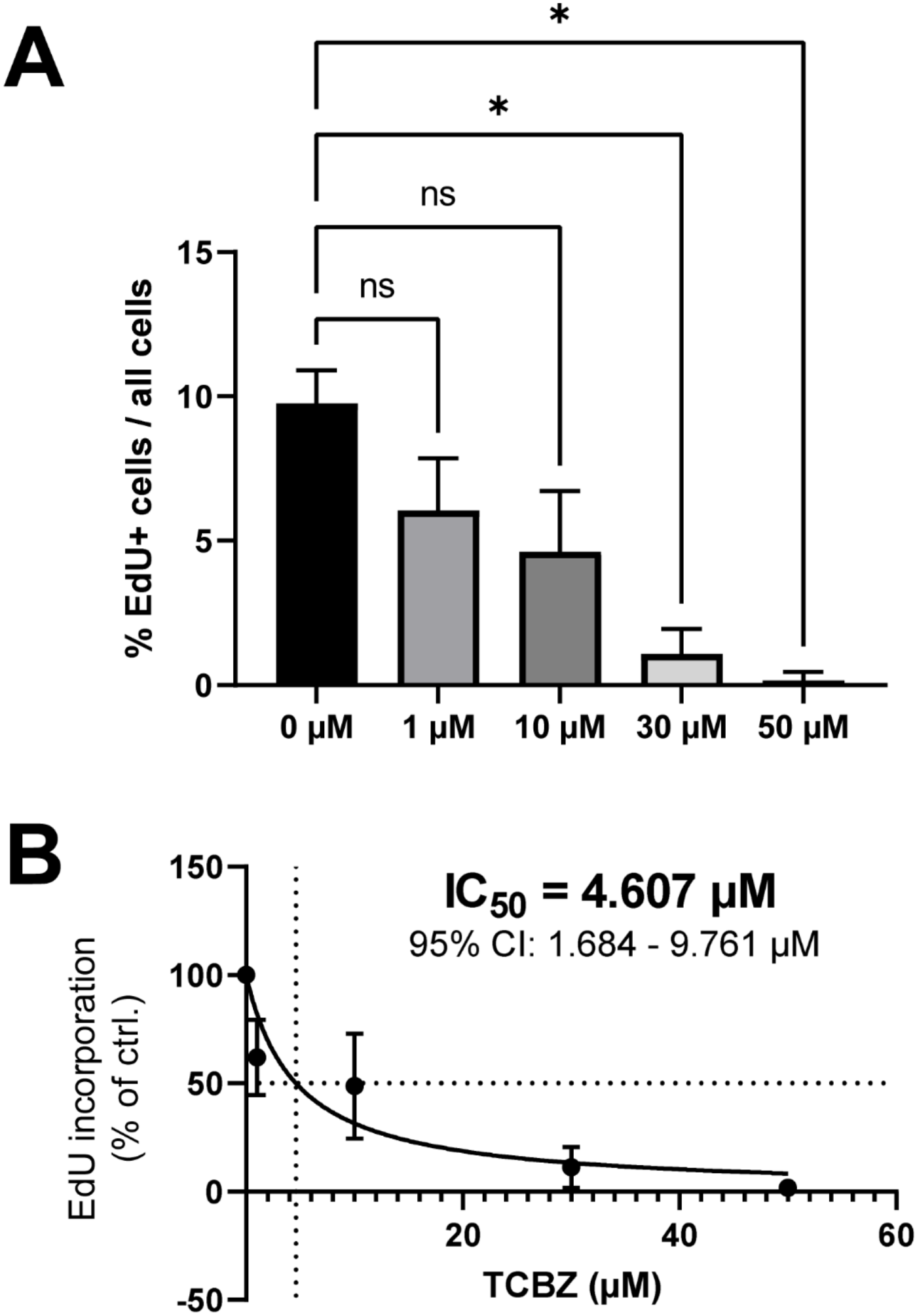
Concentration-dependent inhibition of germinative cell proliferation by TCBZ. (A) Percentage of EdU+ cells relative to the total number of cells (DAPI+ nuclei) in the germinal layer of metacestode vesicles after 14 days of treatment with TCBZ at the indicated concentrations (0, 1, 10, 30, and 50 µM). Following drug exposure, metacestode vesicles were cultivated in drug-free medium for 24 h prior to a 5-h EdU pulse. Three independent biological replicates were performed, each comprising three technical replicates. Three microscopic fields were analyzed per technical replicate. The mean of the three technical replicates within each biological replicate was used as a single value for statistical analysis. Bars represent means ± SD (n = 3 biological replicates). Statistical significance relative to the DMSO control was assessed using one-way ANOVA followed by Dunnett’s multiple comparisons test. ns, not significant; *P* < 0.05 (*), P < 0.01 (**), P < 0.001 (***), *P* < 0.0001 (****). (B) Concentration–response curve for the inhibitory effect of TCBZ on EdU incorporation in germinative cells, based on the data shown in (A) and normalized to the DMSO control. The half-maximal inhibitory concentration (IC₅₀) was determined by nonlinear regression analysis using GraphPad Prism, with the upper and lower plateaus constrained to 100% and 0%, respectively, and the Hill slope constrained to −1. The calculated IC₅₀ was 4.6 µM (95% confidence interval, 1.7–9.8 µM).

As shown in Fig. 2A–C, numerous EdU+ cells were present throughout the germinal layer of metacestode vesicles in the control cultures. Exposure to TCBZ resulted in a pronounced reduction in the number of EdU+ cells, which became particularly apparent at the higher drug concentration. Whereas proliferatively active GC were still readily detectable after treatment with 10 µM TCBZ, only very few EdU+ cells were observed in the germinal layer of metacestode vesicles exposed to 30 µM TCBZ.

Quantification of the proportion of EdU+ cells among all cells of the germinal layer confirmed the pronounced inhibitory effect of TCBZ on GC proliferation (Fig. 2D). In contrast, quantification of DAPI-stained nuclei per unit area of the germinal layer revealed considerably less pronounced differences between the treatment groups. Thus, despite the marked reduction in the proportion of proliferatively active cells, the overall cell density of the germinal layer was largely maintained. This was consistent with our observations on metacestode vesicle morphology (Fig. 1) and indicated that the reduction in the number of EdU+ cells was not simply a consequence of a general loss of cells from the germinal layer. Furthermore, the low numbers of EdU+ cells observed after treatment with 30 µM TCBZ indicated that GC proliferation remained strongly impaired even after a 24-h period in drug-free medium.

To further characterize the concentration dependence of the effects of TCBZ on GC proliferation, we performed a second, independent series of experiments in which metacestode vesicles were exposed to 1, 10, 30, or 50 µM TCBZ for 14 days (Fig. 3). These experiments confirmed the pronounced inhibitory effect of TCBZ observed after 10 days of treatment. With increasing TCBZ concentrations, progressively fewer EdU+ cells were detected in the germinal layer, with GC proliferation being almost completely suppressed at the higher drug concentrations (Fig. 3A). Nonlinear regression analysis of the concentration-response data yielded an IC₅₀ of 4.6 µM (95% confidence interval, 1.7–9.8 µM) for the inhibition of GC proliferation under these experimental conditions (Fig. 3B).

Taken together, the results of both experimental series demonstrate a reproducible and pronounced inhibitory effect of TCBZ on GC proliferation in *E. multilocularis* metacestode vesicles. Particularly noteworthy was the observation that exposure to 30 µM TCBZ for 10 or 14 days resulted in an almost complete loss of EdU+ cells under conditions in which the structural integrity of the metacestode vesicles was largely maintained. These findings were in marked contrast to our previous observations with ABZ, which induced extensive structural damage to metacestode vesicles but did not eliminate proliferatively active GC (Bergmann et al., 2026).

Although these experiments demonstrated that GC proliferation remained strongly impaired after removal of TCBZ, they did not allow us to distinguish between a prolonged but ultimately reversible inhibition of GC proliferation and an irreversible loss of GC function. We therefore next investigated whether parasite tissue exposed to TCBZ or its sulfoxide metabolite retained the capacity to regenerate metacestode vesicles upon drug withdrawal.

### TCBZ and its sulfoxide metabolite abolish the regenerative capacity of parasite tissue

Although the experiments described above demonstrated a pronounced inhibitory effect of TCBZ on GC proliferation, they did not allow us to distinguish between a reversible inhibition of proliferation and an irreversible impairment of GC function. Since the capacity to regenerate metacestode vesicles from primary cell cultures critically depends on the presence of developmentally competent GC (Koziol et al., 2014), we investigated the effects of TCBZ and TCBZ-SX on the capacity of primary cells to generate metacestode vesicles using two complementary experimental approaches (Fig. 4).

**Figure 4.**
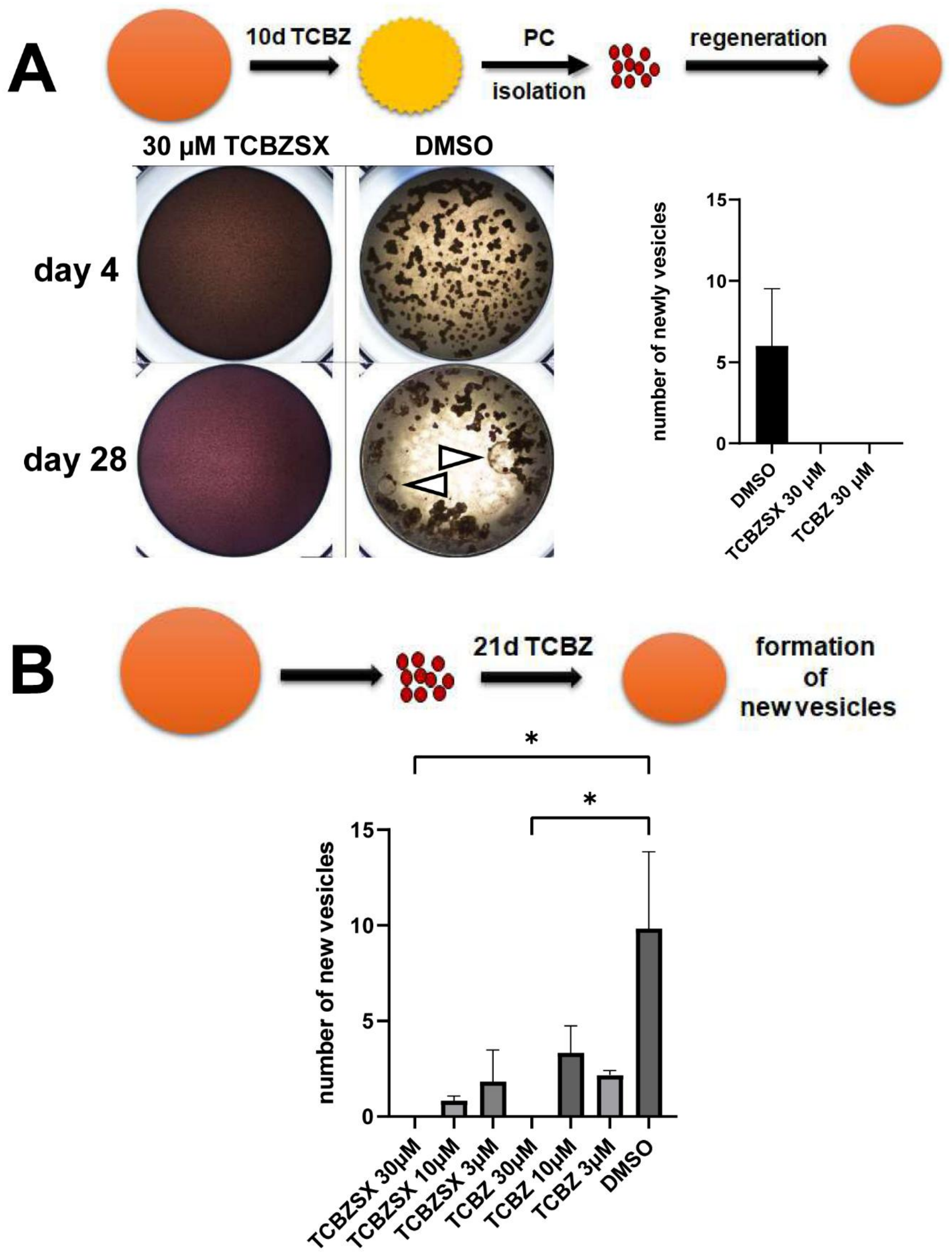
Effects of TCBZ and TCBZ-SX on metacestode vesicle formation from primary cells. (A) Regeneration of metacestode vesicles from primary cells isolated from drug-treated vesicles. As schematically depicted at the top, metacestode vesicles were treated with DMSO, 30 µM TCBZ, or 30 µM TCBZ-SX for 10 days. Primary cells were subsequently isolated and cultured for 28 days in the absence of the compounds. Representative light microscopic images illustrate the formation of cellular aggregates and the subsequent development of metacestode vesicles in primary cell cultures derived from DMSO-treated metacestodes, in contrast to cultures derived from drug-treated metacestodes. The number of newly formed metacestode vesicles per well was determined at the end of the 28-day regeneration period. (B) Effects of TCBZ and TCBZ-SX on vesicle formation from isolated primary cells. Primary cells isolated from untreated metacestode vesicles were cultured in the continuous presence of DMSO, TCBZ, or TCBZ-SX at the indicated concentrations for 21 days, after which the number of newly formed metacestode vesicles per well was determined. (A, B) Three independent biological replicates were performed, each comprising three technical replicates. The mean of the three technical replicates within each biological replicate was used as a single value for statistical analysis. Bars represent means ± SD (n = 3 biological replicates). Statistical significance relative to the DMSO control was assessed using the Kruskal–Wallis test followed by Dunn’s multiple comparisons test. ns, not significant; *P* < 0.05 (*), P < 0.01 (**), P < 0.001 (***), *P* < 0.0001 (****).

In the first approach, intact metacestode vesicles were exposed to 30 µM TCBZ or TCBZ-SX for 10 days, after which primary cells were isolated and cultivated in drug-free medium for 28 days (Fig. 4A). Primary cells isolated from DMSO-treated metacestode vesicles formed prominent cellular aggregates within 4 days of cultivation, from which new metacestode vesicles subsequently developed (Fig. 4A, arrowheads). In contrast, no prominent cellular aggregates were observed in primary cell cultures derived from metacestode vesicles exposed to TCBZ-SX. After 28 days of cultivation, an average of approximately six newly formed metacestode vesicles per well was observed in the control cultures, whereas not a single newly formed vesicle was detected in primary cell cultures derived from metacestodes exposed to either TCBZ or TCBZ-SX. Thus, exposure of intact metacestode vesicles to either compound under conditions that did not result in extensive structural damage to the vesicles was sufficient to completely abolish the regenerative capacity of the subsequently isolated primary cells.

In the second experimental approach, we investigated the effects of TCBZ and TCBZ-SX on metacestode vesicle formation upon direct exposure of primary cells to the compounds. To this end, primary cells isolated from untreated metacestode vesicles were cultivated for 21 days in the continuous presence of 3, 10, or 30 µM TCBZ or TCBZ-SX (Fig. 4B). In the DMSO-treated control cultures, an average of approximately ten newly formed metacestode vesicles per well was observed. In contrast, both TCBZ and TCBZ-SX completely prevented the formation of metacestode vesicles at a concentration of 30 µM. Interestingly, a pronounced reduction in the number of newly formed metacestode vesicles was already apparent at considerably lower concentrations of both compounds. At 3 and 10 µM TCBZ, only approximately two to three newly formed metacestode vesicles per well were observed on average, whereas the corresponding numbers in TCBZ-SX-treated cultures were even lower. Although the differences between these treatment groups and the DMSO control did not reach statistical significance, the results indicated that even relatively low concentrations of TCBZ and TCBZ-SX considerably impaired metacestode development from primary cells.

These observations are in marked contrast to our previous findings with ABZ, where primary cells isolated from metacestode vesicles retained their capacity to regenerate metacestode tissue even after 28 days of drug exposure (Bergmann et al., 2026). Particularly noteworthy is the fact that ABZ-treated metacestodes retained their regenerative capacity despite extensive structural damage, whereas metacestodes exposed to TCBZ or TCBZ-SX lost their regenerative capacity under conditions in which vesicle integrity was largely maintained. Together with the pronounced reduction in the number of EdU+ cells described above, these findings indicated that exposure to TCBZ results in a loss of developmentally competent GC rather than merely a transient inhibition of their proliferative activity. We therefore next investigated the time course of the effects of TCBZ and TCBZ-SX on GC proliferation in primary cell cultures and the capacity of GC to resume proliferation following drug withdrawal.

### Time- and concentration-dependent effects of TCBZ and TCBZ-SX on GC proliferation in primary cell cultures

Having established that prolonged exposure to TCBZ and TCBZ-SX abolished the regenerative capacity of parasite tissue, we next investigated the time dependence of the effects of both compounds on GC proliferation in primary cell cultures. To this end, primary cells isolated from untreated metacestode vesicles were exposed to 20 or 30 µM TCBZ or TCBZ-SX for 3, 7, or 10 days, followed by cultivation in drug-free medium for 24 h prior to a 5-h EdU pulse (Fig. 5).

**Figure 5.**
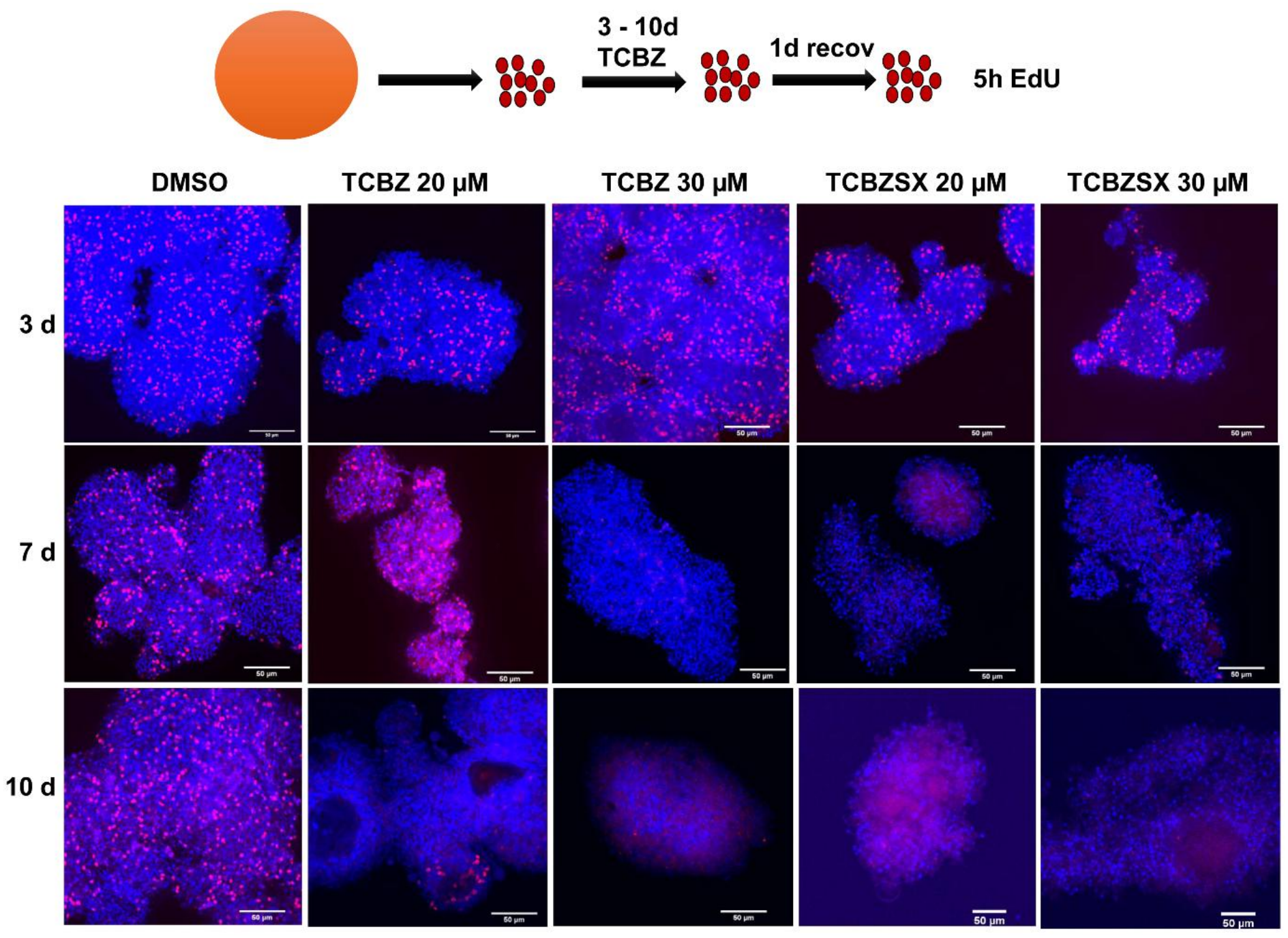
Time- and concentration-dependent effects of TCBZ and TCBZ-SX on proliferating germinative cells in primary cell cultures. As schematically depicted at the top, primary cells were isolated from metacestode vesicles and incubated with DMSO, TCBZ, or TCBZ-SX at the indicated concentrations for 3, 7, or 10 days. Following a recovery period of 24 h in drug-free medium, primary cell cultures were subjected to a 5-h EdU pulse. Representative fluorescence microscopic images of primary cell aggregates are shown below. EdU+ cells are shown in red, and nuclei were counterstained with DAPI (blue). Note that at 20 µM TCBZ-SX, no clearly discernible EdU+ nuclei were detected after 7 days of treatment, whereas small groups of EdU+ cells were still detectable after 10 days of treatment with 20 µM TCBZ (arrowhead). The experiment was performed twice independently with essentially identical results. Due to the difficulties in reliably quantifying individual nuclei in primary cell aggregates, particularly after drug treatment, no quantitative analysis was performed. Scale bars, 50 µm.

In DMSO-treated control cultures, numerous EdU+ cells were present throughout the primary cell aggregates at all three time points investigated. After 3 days of exposure to TCBZ or TCBZ-SX, considerable numbers of EdU+ cells were still detectable in all treatment groups, including those exposed to 30 µM of either compound. More pronounced differences between the treatment groups became apparent after 7 days of drug exposure. Whereas numerous EdU+ cells were still present in primary cell aggregates exposed to 20 µM TCBZ, very few EdU+ cells were detectable after exposure to 30 µM TCBZ. Interestingly, in primary cell aggregates exposed to TCBZ-SX, no clearly discernible EdU+ nuclei were detectable after 7 days of treatment, even at a concentration of 20 µM.

After 10 days of drug exposure, GC proliferation was strongly impaired in all treatment groups. In primary cell cultures exposed to 20 µM TCBZ, however, small, spatially restricted groups of EdU+ cells could still be identified within otherwise largely EdU-negative cellular aggregates (arrowhead in Fig. 5). In contrast, following exposure to 30 µM TCBZ or to either concentration of TCBZ-SX, virtually no distinct EdU+ nuclei were detectable. Nevertheless, cellular aggregates containing considerable numbers of DAPI-stained nuclei were still present under these conditions. These observations indicated that the effects of TCBZ and TCBZ-SX on GC proliferation depended not only on the concentration of the compounds but also on the duration of drug exposure. Furthermore, at 20 µM, the effects of TCBZ-SX on GC proliferation became apparent earlier than those of the parent compound.

The persistence of small groups of proliferatively active GC after 10 days of exposure to 20 µM TCBZ raised the question of whether these cells could give rise to a larger population of proliferating GC upon prolonged cultivation in the absence of the drug. We therefore performed a complementary series of experiments in which primary cells were exposed to 20 or 30 µM TCBZ for 10 days and subsequently cultivated in drug-free medium for an additional 14 days prior to a 5-h EdU pulse (Fig. 6).

**Figure 6.**
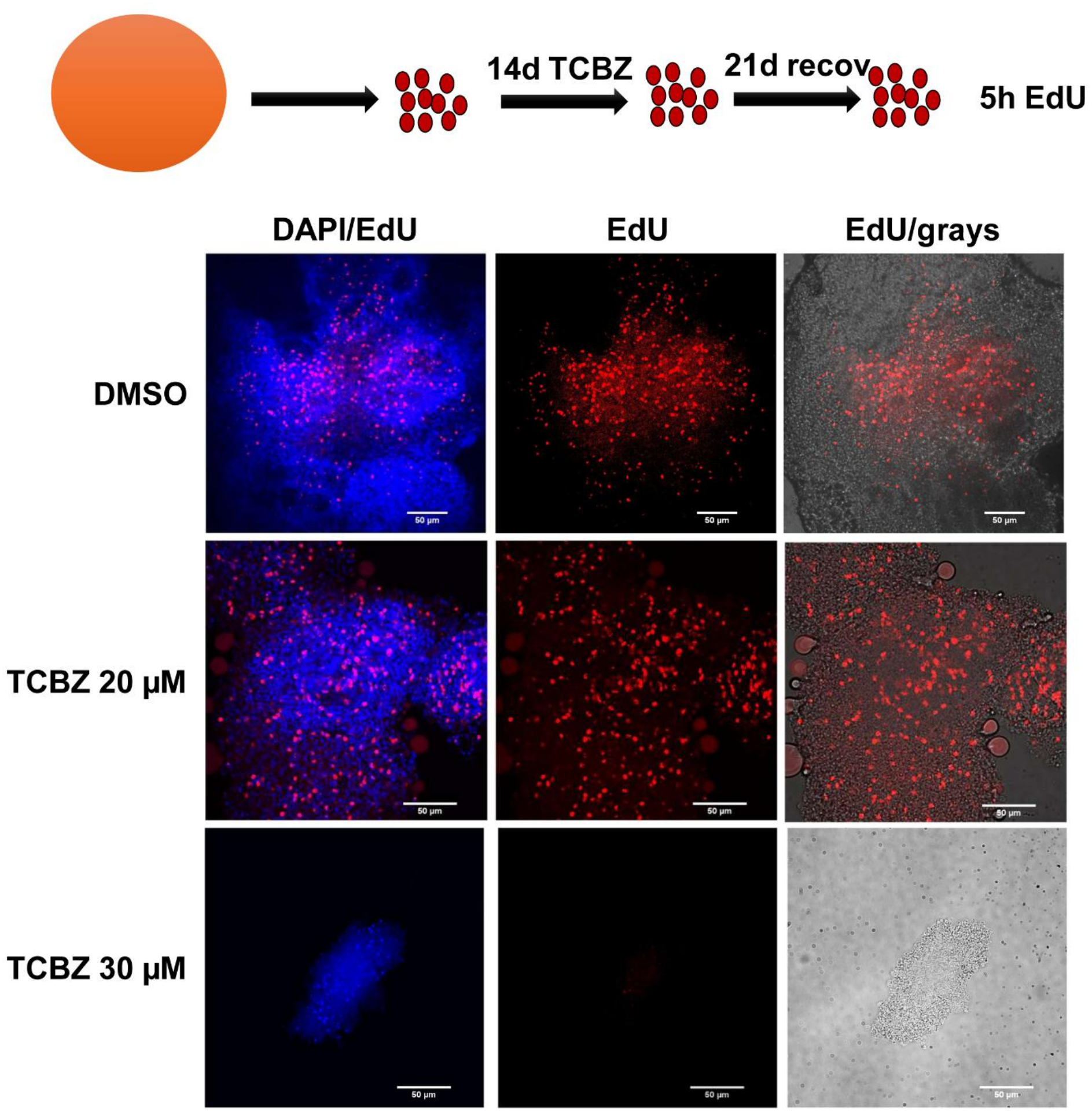
Recovery of germinative cell proliferation following TCBZ treatment of primary cells. As schematically depicted at the top, primary cells were isolated from metacestode vesicles and incubated with DMSO, 20 µM TCBZ, or 30 µM TCBZ for 10 days, followed by a recovery period of 14 days in drug-free medium. Proliferating germinative cells were subsequently visualized by EdU incorporation during a 5-h pulse. Representative fluorescence microscopic images of primary cell aggregates are shown below, with the respective fluorescence channels and TCBZ concentrations indicated. EdU+ cells are shown in red, and nuclei were counterstained with DAPI (blue). Note the presence of numerous EdU+ cells in primary cell aggregates following treatment with 20 µM TCBZ and subsequent recovery, whereas no clearly discernible EdU+ nuclei were detectable following treatment with 30 µM TCBZ, even after 14 days of cultivation in drug-free medium. The experiment was performed twice independently with essentially identical results. Scale bars, 50 µm.

As expected, large cellular aggregates containing numerous EdU+ cells were observed in the DMSO-treated control cultures after this prolonged cultivation period. Interestingly, primary cell cultures previously exposed to 20 µM TCBZ also contained large cellular aggregates with considerable numbers of EdU+ cells. Thus, despite the pronounced reduction in proliferative activity observed after 10 days of exposure to 20 µM TCBZ and 24 h of recovery (Fig. 5), substantial GC proliferation was detectable after 14 days of cultivation in drug-free medium. In marked contrast, primary cell cultures previously exposed to 30 µM TCBZ contained only small cellular aggregates, in which no clearly discernible EdU+ nuclei were detectable even after this prolonged recovery period (Fig. 6). Both experimental series were performed twice independently with essentially identical results.

Taken together, these experiments demonstrate that both drug concentration and duration of exposure are critical determinants of the long-term effects of TCBZ on GC function. Whereas treatment with 20 µM TCBZ for 10 days strongly reduced the number of proliferatively active GC, at least some GC retained the capacity to proliferate extensively upon drug withdrawal. At 30 µM TCBZ, however, no recovery of GC proliferation was observed even after 14 days of cultivation in drug-free medium. Together with the complete failure of primary cells isolated from metacestode vesicles exposed to 30 µM TCBZ or TCBZ-SX for 10 days to regenerate metacestode vesicles (Fig. 4A), these findings provide further evidence that, under these treatment conditions, the effects of TCBZ on GC function extend beyond a transient inhibition of proliferation.

### Combined effects of ABZ and TCBZ on metacestode vesicle integrity and GC proliferation

Given the differential effects of ABZ and TCBZ on metacestode vesicle integrity and GC function, we next investigated whether the effects of the two compounds could be combined. To this end, metacestode vesicles were exposed to 10 µM ABZ and 10 or 30 µM TCBZ, either individually or in combination, for 10 days. Following drug exposure, metacestode vesicles were examined for morphological alterations and, after a 24-h recovery period in drug-free medium, subjected to a 5-h EdU pulse to assess GC proliferation (Fig. 7).

**Figure 7.**
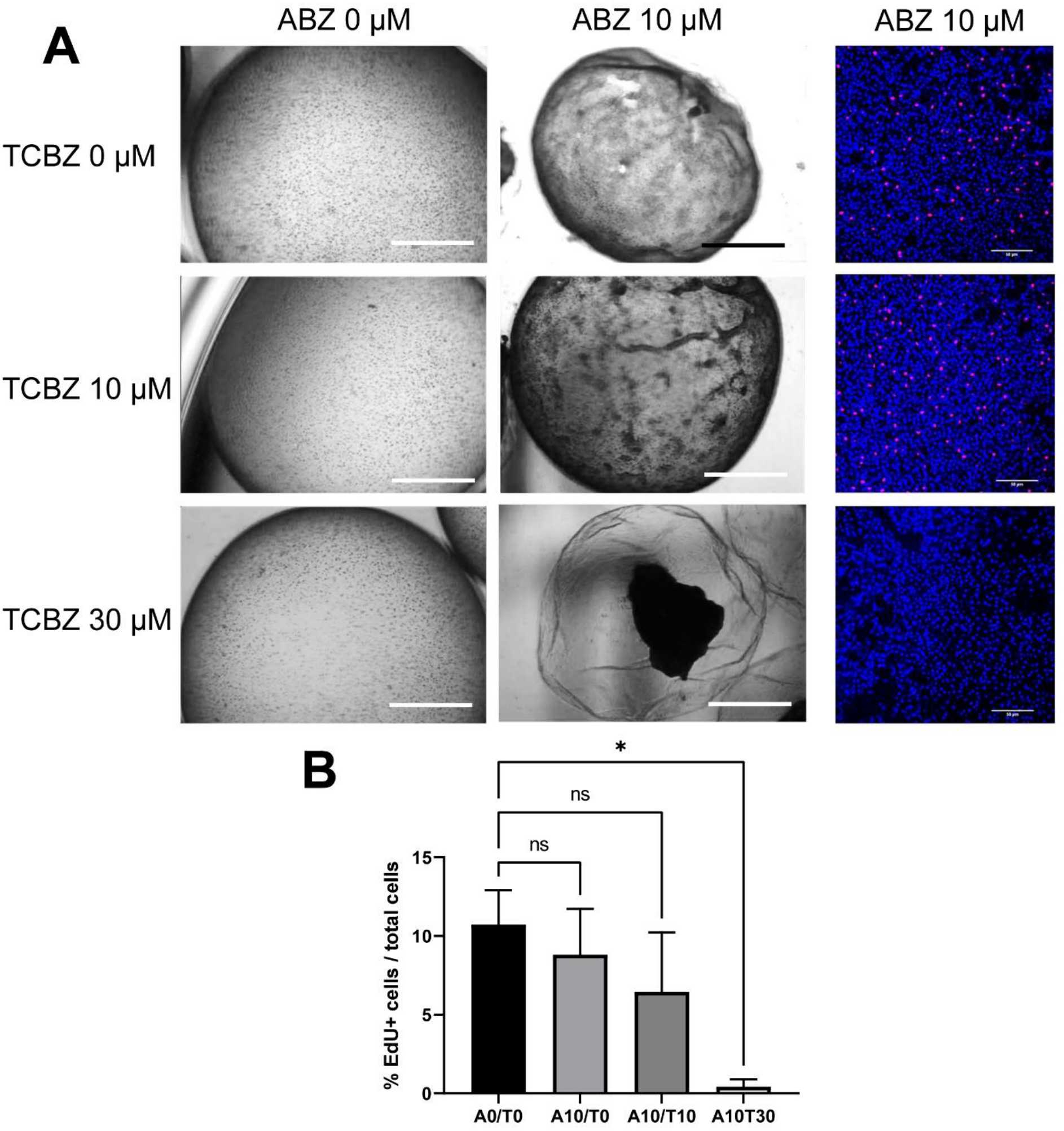
Combined effects of ABZ and TCBZ on metacestode vesicle integrity and germinative cell proliferation. (A) Representative light microscopic images of metacestode vesicles after 10 days of treatment with TCBZ (0, 10, or 30 µM) in the absence (left column) or presence (middle column) of 10 µM ABZ. Representative fluorescence microscopic images of the germinal layer of vesicles treated with 10 µM ABZ alone or in combination with the indicated concentrations of TCBZ are shown in the right column. Following drug exposure, metacestode vesicles were cultivated in drug-free medium for 24 h prior to a 5-h EdU pulse. EdU+ cells are shown in red, and nuclei were counterstained with DAPI (blue). Note the presence of numerous EdU+ cells in structurally compromised vesicles treated with ABZ alone or in combination with 10 µM TCBZ, whereas hardly any EdU+ cells were detectable following combined treatment with 10 µM ABZ and 30 µM TCBZ. Scale bars, 1 mm (light microscopic images) and 50 µm (fluorescence microscopic images). (B) Percentage of EdU+ cells relative to the total number of cells (DAPI+ nuclei) after 10 days of treatment with ABZ alone or in combination with TCBZ, and in DMSO-treated control vesicles. The data for the DMSO-treated control group (0 µM ABZ/0 µM TCBZ) are reproduced from Fig. 2, as both sets of data originate from the same experimental series. Three independent biological replicates were performed, each comprising three technical replicates. Three microscopic fields were analyzed per technical replicate. The mean of the three technical replicates within each biological replicate was used as a single value for statistical analysis. Bars represent means ± SD (n = 3 biological replicates). Statistical significance relative to the DMSO control was assessed using one-way ANOVA followed by Dunnett’s multiple comparisons test. ns, not significant; *P* < 0.05 (*).

In accordance with the results described above (Fig. 1), metacestode vesicles exposed to 10 or 30 µM TCBZ alone retained their characteristic vesicular morphology, and no obvious structural alterations were apparent when compared with DMSO-treated control vesicles (Fig. 7A). In marked contrast, exposure to 10 µM ABZ resulted in pronounced morphological alterations, including deformation of the vesicles and an irregular appearance of the germinal layer. Similar alterations were observed in metacestode vesicles exposed to a combination of 10 µM ABZ and 10 µM TCBZ. Particularly severe structural damage was apparent upon combined treatment with 10 µM ABZ and 30 µM TCBZ, resulting in the complete collapse of the vesicular structure and extensive disorganization of the germinal layer.

Despite the pronounced morphological alterations induced by ABZ, numerous EdU+ cells were detectable throughout the remaining germinal layer of metacestode vesicles exposed to 10 µM ABZ alone (Fig. 7A). Quantification revealed that approximately 9% of all cells were EdU+ under these conditions, compared with approximately 11% in the DMSO-treated control group (Fig. 7B). The difference between these two groups was not statistically significant. Furthermore, the proportion of EdU+ cells in ABZ-treated metacestodes was well within the range typically observed in untreated metacestode vesicles under our culture conditions. Thus, in accordance with our previous observations (Bergmann et al., 2026), extensive structural damage to metacestode vesicles upon ABZ treatment was not accompanied by a significant reduction in the proportion of proliferatively active cells.

Upon addition of 10 µM TCBZ to the ABZ-containing medium, numerous EdU+ cells were still detectable, although their mean proportion among all cells was reduced to approximately 6%. The difference relative to the DMSO-treated control group did not reach statistical significance. In marked contrast, combined treatment with 10 µM ABZ and 30 µM TCBZ resulted in an almost complete absence of EdU+ cells. Although considerable numbers of DAPI-stained nuclei were still present within the remnants of the germinal layer, only very few EdU+ nuclei could be identified. Quantification revealed that the proportion of EdU+ cells was reduced to below 1% under these conditions, a statistically significant reduction relative to the DMSO-treated control group (Fig. 7B). The extent of this reduction was comparable to that observed upon exposure of metacestode vesicles to 30 µM TCBZ in the absence of ABZ (Fig. 2).

Taken together, these experiments demonstrate that the pronounced inhibitory effect of TCBZ on GC proliferation is retained in the presence of ABZ. Whereas exposure to ABZ alone resulted in extensive morphological damage to metacestode vesicles without significantly affecting the proportion of EdU+ cells, combined treatment with ABZ and 30 µM TCBZ resulted in both extensive structural damage and an almost complete loss of proliferative activity among the remaining parasite cells. Thus, the differential effects of ABZ and TCBZ on metacestode vesicle integrity and GC proliferation can be combined by simultaneous exposure of parasite tissue to both compounds.

### Short-term effects of TCBZ on mitotic activity, GC morphology, and Tub-2 distribution

To further characterize the cellular effects of TCBZ, we investigated whether alterations in mitotic activity and GC morphology could already be detected after short-term drug exposure, i.e. well before the pronounced reduction in GC proliferation and the loss of regenerative capacity observed upon prolonged treatment. To this end, metacestode vesicles were incubated for 24 h with 10 µM ABZ, 30 µM TCBZ, or a combination of both compounds and subsequently analyzed for the presence of cells positive for histone H3 phosphorylated at serine 10 (pH3S10), a marker of mitotic cells. Colchicine (100 µM), which interferes with microtubule polymerization and induces mitotic arrest, was included as a control. Due to differences in the final DMSO concentrations in the culture medium, separate solvent controls were included for ABZ alone (DMSO 1) and for TCBZ alone or in combination with ABZ (DMSO 2).

As expected, exposure of metacestode vesicles to colchicine for 24 h resulted in a pronounced accumulation of pH3S10+ cells throughout the germinal layer (Fig. 8A). Quantification revealed an average density of approximately 2,100 pH3S10+ cells per mm² in colchicine-treated metacestode vesicles, compared with approximately 130– 160 cells per mm² in the DMSO-treated control groups (Fig. 8B). A moderate increase in the density of pH3S10+ cells was also observed upon treatment with 10 µM ABZ, although the extent of this increase was considerably less pronounced than that observed upon colchicine treatment.

**Figure 8.**
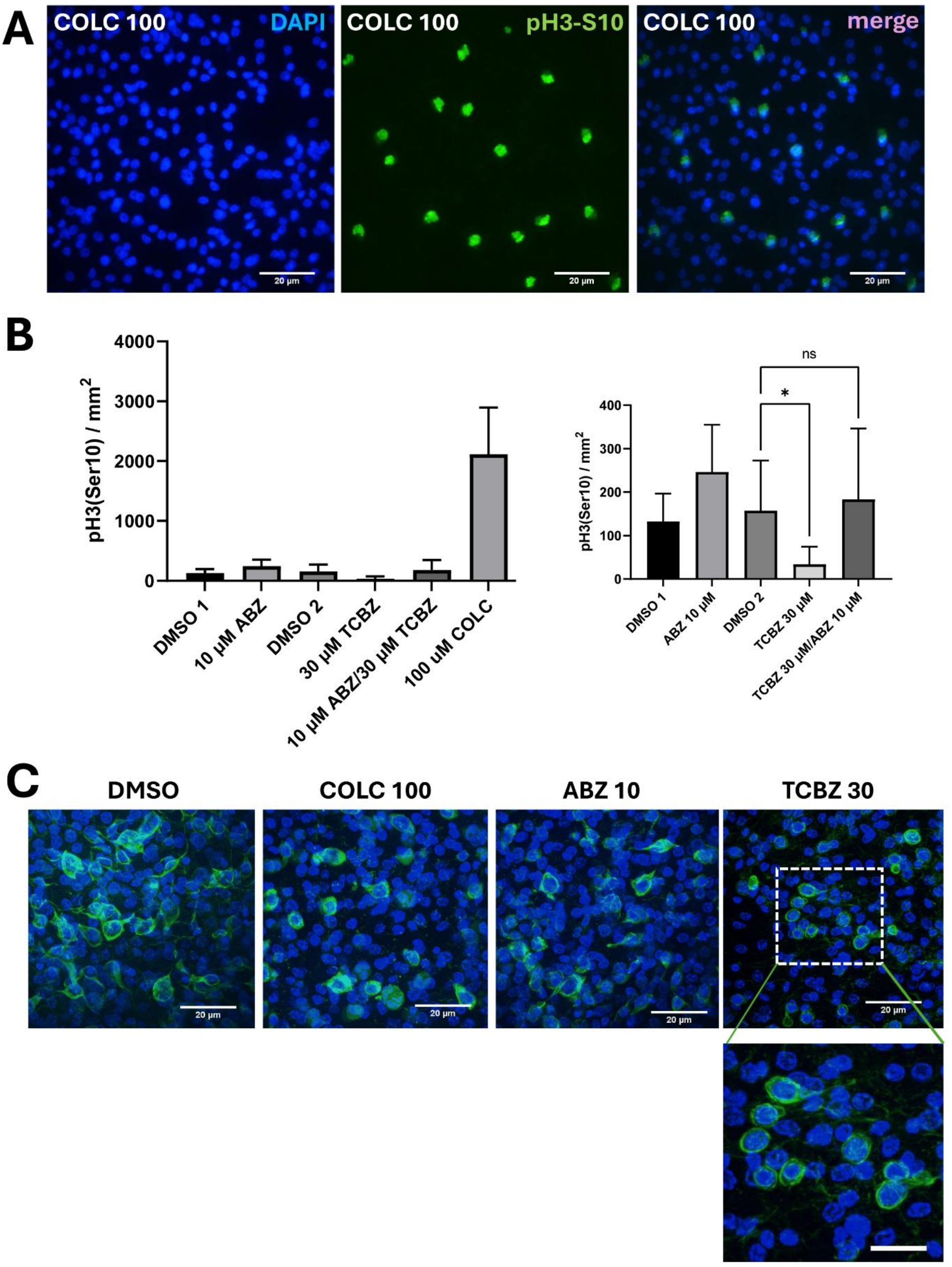
Effects of TCBZ and ABZ on mitotic activity, morphology, and Tub-2 distribution in germinative cells of *E. multilocularis*. Metacestode vesicles were incubated for 24 h with colchicine (COLC, 100 µM), ABZ (10 µM), TCBZ (30 µM), or a combination of ABZ (10 µM) and TCBZ (30 µM). Due to differences in the final DMSO concentrations, separate solvent controls were used for treatment with ABZ alone (DMSO 1) and for treatment with TCBZ alone or in combination with ABZ (DMSO 2). (A) Representative fluorescence microscopic images of the germinal layer of a colchicine-treated metacestode vesicle stained for histone H3 phosphorylated at serine 10 (pH3S10) to visualize mitotic cells. The DAPI and pH3S10 channels and the merged image are shown. (B) Quantification of the density of pH3S10+ cells per mm² of germinal layer. Data are shown for all treatment groups (left) and separately for the groups excluding colchicine (right). Randomly selected microscopic fields from ten vesicles per treatment group were analyzed in a single biological experiment. Bars represent means ± SD (n = 10 technical replicates). Statistical significance relative to DMSO 2 was assessed by one-way ANOVA followed by Dunnett’s multiple comparisons test for the TCBZ and ABZ/TCBZ treatment groups. ns, not significant; *P* < 0.05 (*). (C) Representative fluorescence microscopic images of the germinal layer of metacestode vesicles stained for Tub-2 using the monoclonal antibody Tub 2.1. Note the irregular or elongated morphology of Tub-2+ cells in control vesicles, in contrast to the rounded morphology and predominantly peripheral distribution of Tub-2 in germinative cells following TCBZ treatment, also shown at higher magnification in the inset. Scale bars, 20 µm; inset, 10 µm.

In marked contrast to the effects of colchicine and ABZ, exposure of metacestode vesicles to 30 µM TCBZ resulted in a pronounced reduction in the density of pH3S10+ cells. Whereas approximately 150 pH3S10+ cells per mm² were detected in the corresponding DMSO control, their density was reduced to approximately 30 cells per mm² following TCBZ treatment, corresponding to a reduction of approximately 80%. This difference was statistically significant (Fig. 8B). Interestingly, when TCBZ was administered in combination with 10 µM ABZ, the density of pH3S10+ cells was considerably higher than that observed upon treatment with TCBZ alone and did not differ significantly from that of the corresponding DMSO control. Thus, short-term exposure to TCBZ alone did not result in an accumulation of mitotic cells, as observed with colchicine and, to a lesser extent, with ABZ, but instead resulted in a marked reduction in the density of mitotic cells. This reduction was not observed when ABZ was present during TCBZ treatment.

To investigate whether short-term exposure to TCBZ was also associated with alterations in GC morphology and the intracellular distribution of β-tubulin, we performed immunofluorescence analyses using the Tub-2-specific monoclonal antibody Tub 2.1, which preferentially labels GC within the germinal layer (Bergmann et al., 2026). In DMSO-treated metacestode vesicles, many Tub-2+ cells displayed irregular or elongated cell bodies with prominent cytoplasmic extensions (Fig. 8C). Tub-2 immunoreactivity was distributed throughout the cytoplasm of these cells and extended into their cytoplasmic processes. Although alterations in GC morphology were also apparent following treatment with colchicine or ABZ, numerous Tub-2+ cells with irregular outlines and cytoplasmic extensions were still detectable, particularly in ABZ-treated metacestodes.

A particularly conspicuous alteration in GC morphology was observed following exposure to 30 µM TCBZ. Under these conditions, many Tub-2+ cells displayed a rounded morphology, with relatively smooth cell outlines and a lack of prominent cytoplasmic extensions. Furthermore, the Tub-2 signal in many of these cells was predominantly concentrated at the periphery of the cell body, giving rise to a characteristic ring-like staining pattern surrounding the DAPI-stained nucleus (Fig. 8C, enlarged inset). This staining pattern differed markedly from the more extensive cytoplasmic distribution of Tub-2 observed in GC of DMSO-treated metacestode vesicles.

Taken together, these experiments indicate that alterations in both mitotic activity and GC morphology are already apparent after 24 h of TCBZ exposure. The effects of TCBZ on mitotic activity differed markedly from those observed with colchicine and ABZ and were influenced by the presence of ABZ. Furthermore, the pronounced alterations in GC morphology and the intracellular distribution of Tub-2 suggest that changes in the organization of the GC cytoskeleton are among the early cellular responses to TCBZ exposure.

### Effects of benzimidazoles on cellular ATP levels in primary cell cultures

In our previous study, we observed that neither ABZ nor its sulfoxide metabolite significantly affected the metabolic activity of *E. multilocularis* primary cell cultures in a resazurin-based viability assay (Bergmann et al., 2026). Given the markedly different effects of ABZ and TCBZ on GC proliferation and regenerative capacity, we finally investigated whether differential effects of these compounds on parasite cells could also be detected using an ATP-based cell viability assay (CellTiter-Glo). In addition to providing an independent assessment of the effects of the different benzimidazoles on primary cell cultures, these experiments were intended to determine whether measurements of cellular ATP levels could provide a technically less demanding and potentially scalable approach for the identification of compounds displaying TCBZ-like activity against parasite cells.

To this end, primary cell cultures were exposed to different concentrations of ABZ, ABZ-SX, TCBZ, or TCBZ-SX for 3 days, after which cellular ATP levels were determined. Three independent biological replicates were performed, and luminescence signals were expressed relative to those obtained from the corresponding DMSO-treated control cultures.

In agreement with our previous observations using the resazurin-based assay, neither ABZ nor ABZ-SX resulted in a statistically significant reduction in ATP levels in primary cell cultures (Fig. 9A). Even at concentrations of up to 50 µM, neither compound exerted a pronounced inhibitory effect on the luminescence signal. Thus, despite the extensive structural alterations induced by ABZ in metacestode vesicles, short-term exposure of primary cell cultures to ABZ or its sulfoxide metabolite did not result in a detectable reduction in overall cellular ATP levels.

**Figure 9.**
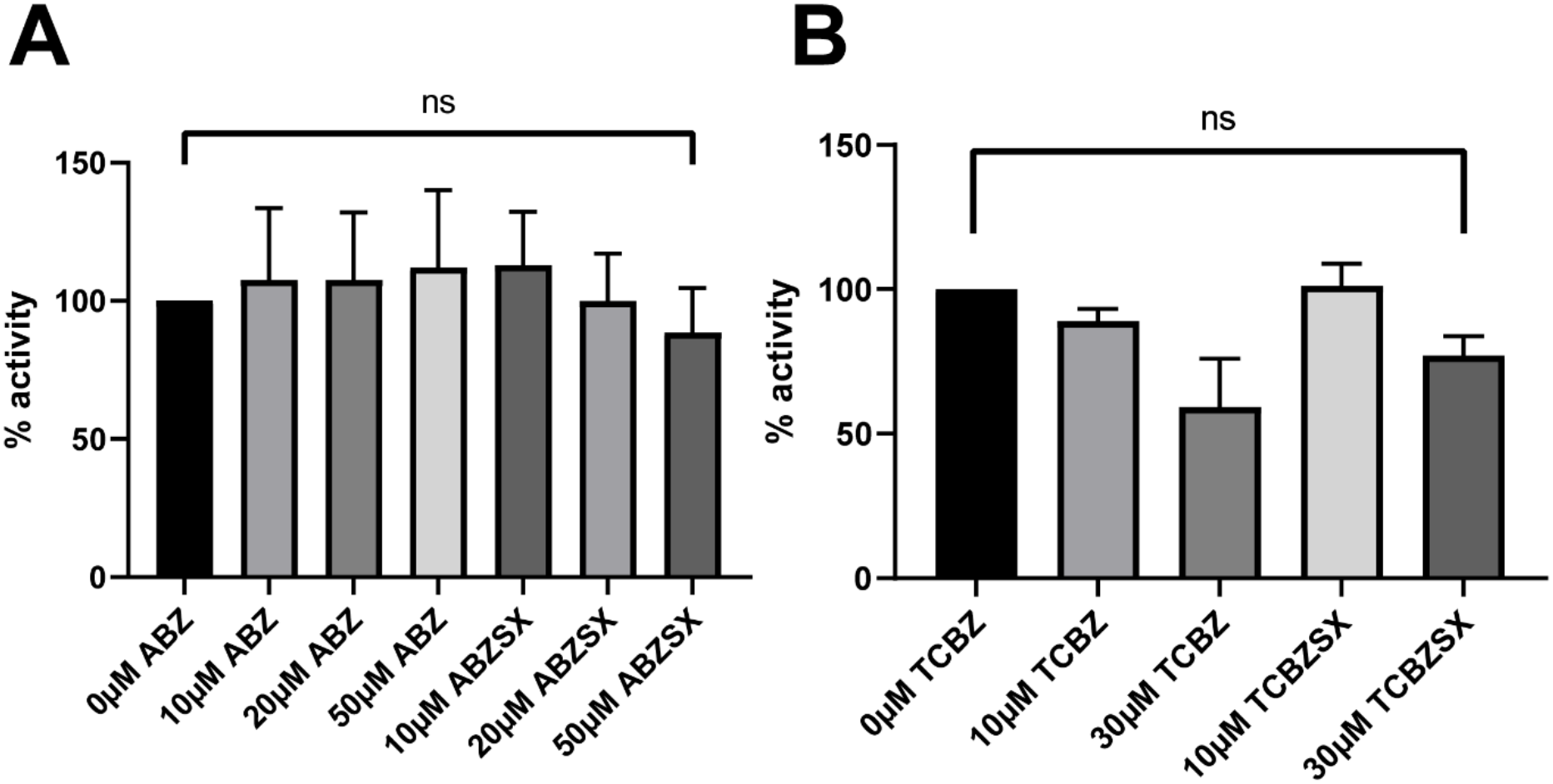
Effects of ABZ and TCBZ and their respective sulfoxide metabolites on cellular ATP levels in *E. multilocularis* primary cell cultures. Primary cells isolated from metacestode vesicles were incubated for 3 days with (A) ABZ or albendazole sulfoxide (ABZ-SX) or (B) TCBZ or TCBZ-SX at the indicated concentrations. Cellular ATP levels were subsequently determined using the CellTiter-Glo luminescence assay and are expressed relative to those of the respective DMSO-treated control cultures (100%). Three independent biological replicates were performed, each comprising three technical replicates. The mean of the three technical replicates within each biological replicate was used as a single value for statistical analysis. Bars represent means ± SD (n = 3 biological replicates). Statistical significance relative to the respective DMSO control was assessed separately for (A) and (B) using repeated measures one-way ANOVA with Geisser–Greenhouse correction followed by Dunnett’s multiple comparisons test. ns, not significant.

In contrast to the observations made with ABZ and ABZ-SX, exposure of primary cell cultures to TCBZ resulted in a concentration-dependent decrease in mean ATP levels (Fig. 9B). At a concentration of 30 µM TCBZ, mean ATP levels amounted to approximately 58% of those determined in the corresponding DMSO-treated control cultures. A similar, albeit less pronounced, tendency was observed upon exposure to TCBZ-SX. At 30 µM TCBZ-SX, mean ATP levels amounted to approximately 75% of those determined in the control cultures. However, neither of these reductions reached statistical significance.

Although the results obtained with the ATP-based assay indicated differences in the effects of ABZ and TCBZ on primary cell cultures, it is noteworthy that considerable numbers of proliferatively active GC were still detectable after 3 days of exposure to TCBZ or TCBZ-SX (Fig. 5). Furthermore, whereas the inhibitory effects of TCBZ and TCBZ-SX on GC proliferation and metacestode vesicle formation were particularly pronounced upon prolonged drug exposure, neither compound significantly reduced cellular ATP levels within 3 days. Under the experimental conditions employed here, measurements of total cellular ATP levels thus did not provide a reliable alternative to the direct assessment of GC proliferation and the regenerative capacity of parasite tissue.

## Discussion

In this work, we demonstrate that triclabendazole (TCBZ), an anthelmintic widely used in human and veterinary medicine (Fairweather et al., 2020), preferentially affects the stem cells of *E. multilocularis*. We have recently shown that the predominantly parasitostatic activity of ABZ, the principal drug used for the treatment of AE (Autier et al., 2024), is associated with the relative insensitivity of parasite GC to this compound (Bergmann et al., 2026). Since GC are the only source of new cells in the metacestode, their elimination or irreversible inactivation is a prerequisite for curing AE by chemotherapy. As shown here, another member of the benzimidazole family can achieve a lasting loss of GC function in vitro. Following treatment with TCBZ or its pharmacologically active sulfoxide metabolite, parasite tissue lost its capacity to regenerate metacestode vesicles, and under the most effective treatment conditions we found no evidence for the recovery of a proliferating GC population upon prolonged cultivation in the absence of the drug. Since TCBZ is already approved for human use (Gandhi et al., 2019) and affects a cell population that is relatively insensitive to ABZ, our findings provide a rationale for the development of parasiticidal treatment regimens for AE based on the complementary activities of the two compounds.

A striking difference between the activities of ABZ and TCBZ against *E. multilocularis* is apparent from their effects on metacestode vesicle morphology. Whereas incubation in the presence of 10 µM ABZ leads to extensive damage to the tegument within a few days and eventually to the collapse of the vesicles (Bergmann et al., 2026), metacestode vesicles remain largely intact for considerably longer periods in the presence of even 30 µM TCBZ. This is even though numerous proliferating GC are still present in ABZ-treated vesicles, whereas hardly any can be detected in TCBZ-treated vesicles. We have previously shown that metacestode vesicles experimentally depleted of GC retain their structural integrity for some time but collapse several weeks later (Schubert et al., 2014; Koziol et al., 2014). We assume that this is due to the continuous loss of differentiated cells during normal tissue turnover, which can no longer be replaced in the absence of functional GC. The eventual collapse of TCBZ-treated metacestode vesicles can be explained along the same lines. Hence, although ABZ-treated metacestodes can still regenerate despite extensive damage to differentiated tissues, TCBZ-treated metacestodes have already lost their regenerative capacity at a time when they appear morphologically intact.

The activity of TCBZ against *E. multilocularis* metacestode vesicles has previously been investigated by Richter et al. (2013), who observed damage to the vesicles upon incubation in the presence of relatively high concentrations of the compound. At the time of these investigations, the stem cell system of *E. multilocularis* had not yet been characterised in detail, and the authors did not address the effects of TCBZ on GC. As we subsequently demonstrated, GC are the only proliferating cells of the metacestode and give rise to its differentiated cell types (Koziol et al., 2014). As long as developmentally competent GC survive drug treatment, therefore, even extensively damaged parasite tissue can regenerate. Conversely, parasite tissue that has been depleted of functional GC is no longer capable of sustained growth, irrespective of the condition of its differentiated cells. Considering these findings, the activity of TCBZ against *E. multilocularis* has probably been considerably underestimated. In particular, its effects on GC are precisely those that are lacking in the currently employed ABZ- and mebendazole-based treatment regimens for AE.

That TCBZ preferentially affects GC of the *E. multilocularis* metacestode is supported by several lines of evidence obtained in this work. In two independent series of experiments on metacestode vesicles, we observed a concentration-dependent reduction in the proportion of EdU+ cells at drug concentrations at which the structural integrity of the vesicles was still largely preserved (Figs. 1–3). Furthermore, primary cells isolated from drug-treated metacestode vesicles were no longer capable of generating new vesicles, even after 28 days of cultivation in drug-free medium (Fig. 4A). Experiments using primary cell cultures revealed a time-dependent loss of EdU+ cells and, at sufficiently high TCBZ concentrations, no detectable recovery of GC proliferation within 14 days of drug withdrawal (Figs. 5 and 6). Of particular importance for AE chemotherapy is that we also observed pronounced effects on GC proliferation and parasite regeneration with TCBZ-SX, the major pharmacologically active metabolite of TCBZ. Interestingly, whereas small groups of EdU+ cells were still detectable after 10 days of exposure to 20 µM TCBZ, substantial GC proliferation was observed after subsequent cultivation in drug-free medium. These findings illustrate that a pronounced reduction in the number of proliferating GC is not necessarily sufficient to permanently prevent parasite growth. Rather, it is the lasting loss of the proliferative and developmental capacity of the entire GC population that must be achieved.

What could be the molecular basis for the striking differences in the susceptibility of GC to ABZ and TCBZ? In our previous work we identified a β-tubulin isotype, Tub-2, which is specifically expressed in GC and forms the mitotic spindle in these cells (Bergmann et al., 2026). Interestingly, whereas the two other β-tubulin isotypes expressed in the metacestode carry a phenylalanine residue at position 200, Tub-2 carries a tyrosine at this position. The nature of the amino acid residue at position 200 of β-tubulin is a major determinant of susceptibility to ABZ and related benzimidazoles in organisms as diverse as nematodes, fungi and protozoa (Kwa et al., 1994; Katiyar et al., 1994; Paluh et al., 2004). Furthermore, Tub-2 carries a tyrosine residue at position 167. Using CRISPR/Cas9-mediated genome editing in *C. elegans*, Dilks et al. (2020) demonstrated that the F167Y and F200Y substitutions in β-tubulin can each confer resistance to ABZ and fenbendazole. The presence of both tyrosine residues in Tub-2 thus lends further support to our notion that the expression of this particular β-tubulin isotype accounts, at least in part, for the relative insensitivity of GC to ABZ. Interestingly, several of the β-tubulin isotypes of *F. hepatica* also carry a tyrosine at position 200 (Ryan et al., 2008), including the isotype for which the highest transcript levels were measured in adult liver flukes (Fuchs et al., 2013). Whereas this is in line with the low activity of ABZ against *F. hepatica*, the parasite is highly susceptible to TCBZ. These observations indicate that the presence of Y200 in β-tubulin, which is associated with reduced susceptibility to ABZ, does not necessarily confer reduced susceptibility to TCBZ.

Experimental support for this notion comes from the work of Garge et al. (2021), who analysed the susceptibility of yeast cells expressing different human β-tubulin isotypes to a variety of compounds that interfere with microtubule function. Of particular interest in the context of our work is that yeast cells expressing the Y200-containing human β-tubulin isotype TUBB4 were largely resistant to ABZ but susceptible to TCBZ (Garge et al., 2021; Figs. S5 and S6). Furthermore, molecular modelling studies by Robinson et al. (2004) and Ranjan et al. (2017) suggest that ABZ and TCBZ differ in the way they interact with β-tubulin, and different regions within the colchicine-binding domain have been proposed as interaction sites for the two compounds. Given these findings and the GC-specific expression of Tub-2 in *E. multilocularis*, we consider this β-tubulin isotype a prime candidate for a molecular target of TCBZ in GC. Whether the presence of tyrosine residues at positions 167 and 200 contributes to the susceptibility of Tub-2 to TCBZ remains to be established experimentally. More generally, however, these observations indicate that the presence of a β-tubulin isotype that confers resistance to ABZ and related compounds should not be taken as an indication of resistance to benzimidazoles in general.

That TCBZ affects the cytoskeleton of GC is also indicated by our immunofluorescence analyses. Whereas GC in untreated metacestode vesicles are rather irregular in shape and often have several cytoplasmic extensions, many GC in vesicles that had been incubated for only 24 h in the presence of TCBZ were round, with Tub-2 mostly localised to the periphery of the cells. Effects of TCBZ and its metabolites on cellular structures and processes that depend on microtubules have also been described for *F. hepatica* (Stitt and Fairweather, 1993; Halferty et al., 2009; Fairweather et al., 2020). The morphology of GC in TCBZ-treated metacestode vesicles is somewhat reminiscent of that of animal cells that round up prior to cell division, a process that involves considerable reorganisation of the cytoskeleton (Matthews et al., 2012; Ramkumar and Baum, 2016). Interestingly, however, the number of mitotic GC was considerably reduced upon TCBZ treatment, whereas incubation in the presence of colchicine and, to a lesser extent, ABZ resulted in an accumulation of mitotic GC. Hence, although all three compounds appear to interfere with the cytoskeleton of GC, their effects on cell cycle progression are apparently different. Whereas colchicine prevents the progression of GC through mitosis, the effects of TCBZ are consistent with an impairment of cell cycle progression prior to mitosis. It will thus be interesting to establish whether the rounding up of GC in the presence of TCBZ is related to the cytoskeletal rearrangements that normally occur prior to mitosis and how TCBZ affects the function of Tub-2 during this process.

Recently, Kämpfer et al. (2026) identified mitochondrial succinate dehydrogenase (SDH) of *E. multilocularis* as a target of TCBZ and its metabolites. Interestingly, SDH activity was not affected by several other benzimidazoles, including ABZ. In line with the findings of Kämpfer et al. (2026), who observed a stronger inhibition of SDH by TCBZ than by TCBZ-SX, we observed a greater reduction in mean ATP levels in primary cell cultures treated with TCBZ than in those treated with TCBZ-SX, although neither reduction reached statistical significance. Since GC constitute only a fraction of the cells in primary cell cultures (Koziol et al., 2014) and have a cell cycle of approximately 3–4 days (Cheng et al., 2017; Herz et al., 2024), it is unlikely that inhibition of GC proliferation alone would account for a considerable reduction in total cellular ATP levels within 3 days of incubation. In fact, numerous EdU+ cells were still present in primary cell cultures after 3 days of TCBZ treatment. We therefore consider it likely that the observed reduction in mean ATP levels is related to the activity of TCBZ against mitochondrial SDH.

Interestingly, whereas TCBZ was more effective than TCBZ-SX in inhibiting SDH activity, our experiments using primary cell cultures indicated that the effects of TCBZ-SX on GC proliferation were apparent earlier than those of the parent compound at 20 µM (Fig. 5). Furthermore, none of the four genes encoding SDH components investigated by Kämpfer et al. (2026) (EmuJ_000422600, EmuJ_000416200, EmuJ_000980600, and EmuJ_001043550) belongs to the germinative cell-associated genes identified by Herz et al. (2024). Our recent single-cell transcriptomic data indicate only a slight enrichment of the corresponding transcripts in GC (Loos et al., 2026). Although GC may differ from differentiated parasite cells in their susceptibility to interference with mitochondrial metabolism, these observations do not provide an obvious explanation for the preferential activity of TCBZ against GC solely on the basis of SDH inhibition. In contrast, the almost exclusive expression of a particular β-tubulin isotype in GC offers a relatively simple explanation for the differential susceptibility of parasite cell types to TCBZ. We therefore favour Tub-2 as a candidate for a major molecular target of TCBZ in GC, although direct biochemical evidence for an interaction of TCBZ with Tub-2 is still lacking and inhibition of SDH may also contribute to the eventual loss of GC function.

Irrespective of the precise mechanism by which TCBZ affects GC, the differential activities of ABZ and TCBZ against parasite cell populations suggest that the two compounds should complement each other in AE chemotherapy. Indeed, upon incubation of metacestode vesicles in the presence of both ABZ and TCBZ we observed extensive damage to the vesicles, as is typical of ABZ treatment, and hardly any EdU+ cells, as is typical of TCBZ treatment. Interestingly, however, when we analysed the number of mitotic GC after 24 h of incubation, the reduction observed in the presence of TCBZ was no longer apparent when ABZ was also present. One possible explanation for this observation is that ABZ and TCBZ interfere with each other’s effects on Tub-2 function. If both compounds interact with Tub-2, their effects on GC might depend not only on their respective concentrations but also on the order in which the cells are exposed to the compounds. Although further biochemical and cell biological investigations are required to address this possibility, our observations suggest that simultaneous administration of ABZ and TCBZ might not necessarily be the most effective way of exploiting their complementary activities. For the development of treatment regimens based on these compounds, we therefore consider it particularly important to investigate the effects of sequential or alternating exposure of parasite tissue to ABZ and TCBZ.

Our findings are also relevant to the screening of compounds for parasiticidal activity against *Echinococcus*. Over the past years, several methods have been developed that allow the screening of relatively large numbers of compounds for their activity against metacestode vesicles or primary cell cultures (Stadelmann et al., 2010; Lundström-Stadelmann et al., 2019; Kaethner et al., 2023). If we had assessed the activities of ABZ and TCBZ solely based on their effects on metacestode vesicle integrity within the first two weeks of incubation, we would have concluded that ABZ is by far the more effective compound. With respect to the regenerative capacity of the parasite, however, the opposite is true. Similar considerations apply to assays that measure the metabolic activity of primary cell cultures. As we have shown previously, these cultures contain a variety of differentiated cell types in addition to GC (Koziol et al., 2014; Herz et al., 2024; Herrmann et al., 2026). Compounds that specifically interfere with GC proliferation need not, therefore, have pronounced effects on the overall metabolic activity of the cultures, particularly when relatively short incubation periods are employed. Conversely, a compound that considerably reduces the metabolic activity of parasite cells need not affect the capacity of surviving GC to regenerate the parasite after drug withdrawal. Since it is ultimately this capacity that must be abolished to achieve a cure of AE, we consider it important to include assays for GC proliferation and, in particular, for parasite regeneration after drug withdrawal in the screening of compounds for parasiticidal activity.

An important aspect of our findings is that the concentrations of TCBZ-SX at which we observed a loss of the regenerative capacity of *E. multilocularis* in vitro are in the range of total plasma concentrations that can be achieved in mammals upon administration of TCBZ at doses routinely used for the treatment of fascioliasis. In sheep and cattle, peak plasma concentrations of TCBZ-SX of approximately 30–35 µM have been reported after administration of 10 mg TCBZ per kg body weight (Hennessy et al., 1987; Mestorino et al., 2008). Of particular interest are the data of Lecaillon et al. (1998), who measured a mean peak plasma concentration of TCBZ-SX of 38.6 µM in patients with fascioliasis who had received approximately 10 mg TCBZ per kg body weight after food intake. Hence, the concentration of TCBZ-SX at which we observed a complete loss of the regenerative capacity of parasite tissue in vitro (30 µM) is lower than the mean peak total plasma concentration of this metabolite that can be achieved in humans after a single dose of TCBZ. However, since TCBZ-SX is highly protein-bound in plasma and since in our experiments the parasite was continuously exposed to the compound for 10 days, further investigations are required to establish to what extent TCBZ-SX reaches AE lesions and for how long GC within these lesions are exposed to effective concentrations of the compound.

In devising treatment regimens for AE that involve TCBZ, particular attention will have to be paid to the duration of treatment and the intervals at which the compound is administered. The presence of Y200 in most mammalian β-tubulin isotypes is considered an important reason for the relatively low toxicity of ABZ and related compounds towards mammalian cells. As indicated by the data of Garge et al. (2021), the presence of Y200 does not provide the same degree of protection against TCBZ. Furthermore, mitochondrial SDH of mammalian origin is also susceptible to TCBZ and its metabolites (Kämpfer et al., 2026). Since the treatment of fascioliasis with TCBZ usually involves only one or two administrations of the compound, its tolerability upon prolonged or repeated administration in humans remains to be established. It should be considered, however, that continuous exposure of the parasite to TCBZ might not be necessary to achieve the elimination or irreversible inactivation of GC.

In this respect, it is interesting that even at TCBZ concentrations at which we could hardly detect any EdU+ cells after 10 days of incubation, numerous GC were still incorporating EdU after 3 days of incubation. Together with our observations on GC morphology and the number of mitotic GC after 24 h of incubation, this raises the possibility that GC are particularly susceptible to TCBZ during a certain phase of their cell cycle. The cell cycle of proliferating GC of *E. multilocularis* has been estimated to last approximately 3–4 days (Koziol et al., 2014; Cheng et al., 2017; Herz et al., 2024). Repeated exposure of the parasite to TCBZ at intervals of several days might thus allow us to target GC as they pass through the susceptible phase of their cell cycle without having to maintain high plasma concentrations of TCBZ-SX throughout the treatment period. Furthermore, since ABZ causes extensive damage to the tegument of the metacestode, which constitutes a barrier between the cells of the germinal layer and the surrounding medium, treatment of the parasite with ABZ prior to the administration of TCBZ might facilitate access of TCBZ-SX to GC. A treatment regimen in which periods of ABZ administration alternate with repeated short-term exposure to TCBZ therefore appears particularly attractive. Using the in vitro cultivation systems for *E. multilocularis* metacestode vesicles and primary cells (Spiliotis et al., 2004, 2008, 2010), we can now address these possibilities experimentally and establish which combinations of treatment periods with ABZ and TCBZ are most effective in abolishing the regenerative capacity of the parasite. The most promising of these treatment regimens could subsequently be tested in animal models of AE.

Taken together, our findings demonstrate that the relative insensitivity of *E. multilocularis* stem cells to ABZ does not extend to all benzimidazoles. In contrast to ABZ, TCBZ and its pharmacologically active sulfoxide metabolite can abolish the regenerative capacity of parasite tissue in vitro. Given the complementary activities of ABZ and TCBZ against the parasite and the fact that both compounds are already approved for human use, the development of treatment regimens based on these two benzimidazoles represents a promising approach towards parasiticidal chemotherapy of AE.

## Acknowledgements

This work was funded by the Manfred Wellhöfer foundation (Schwarzenbruck, Germany) as grant 824000 (to KB). AK was supported by a fellowship of the Heiwa Nakajima foundation (https://www.isc.tokushima-u.ac.jp/english/scholarships/3807/) under grant number [AK-1-2019]. JL was supported by a fellowship (fonds 872929) of the Alexander von Humboldt Foundation (https://www.humboldt-foundation.de/). PZ was supported by a personal fellowship of the Würzburg graduate school of life sciences (GSLS; https://www.graduateschools.uni-wuerzburg.de/life-sciences/). The authors are indebted to Dirk Radloff for excellent technical assistance. Uriel Koziol is thanked for many helpful discussions.

